# Rewiring transcription-regulatory sequence circuits constrains fitness recovery in a CPER-rescued infectious bronchitis virus

**DOI:** 10.64898/2026.12.21.775964

**Authors:** Irfan Gul, Nadeem Shabir, Amreena Hassan, Ehtisham-ul Haq, Riaz A Shah, Mohammad Faizal Abdul-Careem

## Abstract

Infectious bronchitis virus (IBV) causes substantial economic losses to the poultry industries worldwide, while the extensive genetic evolution and frequent recombination events complicate disease control. Coronavirus transcription-regulatory sequences (TRSs) mediate discontinuous RNA transcription through interactions between leader and body TRSs, and alterations in these sequences can influence viral replication. Here, we established a circular polymerase extension reaction (CPER)-based reverse-genetics platform for the IBV H120 vaccine strain and investigated the effects of TRS rewiring on viral RNA output and fitness recovery in mixed TRS backgrounds. Whole-genome sequencing generated a 27,653-nt H120 consensus genome (GenBank PQ902092), assembled from eight overlapping cDNA fragments and a synthetic regulatory linker. CPER-derived H120 was rescued in primary chicken embryo fibroblasts and exhibited viral RNA output comparable to parental H120 in embryonated eggs. Two endogenous body TRS motifs, 5′-CTTAACAA-3′ and 5′-CTGAACAA-3′, were used to generate TRS-1 and TRS-2 configurations. TRS-1 was associated with an approximately 45% reduction in viral RNA output, while incorporation of wild-type TRS elements permitted partial recovery. TRS-2 was associated with an approximately 50% reduction, and four of six TRS-2/wild-type chimeras showed further reductions relative to the TRS-2 parent. The reduction associated with TRS-2 persisted throughout 72 h, although the difference from CPER-rescued H120 narrowed over time. These findings establish CPER as a practical platform for IBV genome engineering and demonstrate that TRS recircuiting influences viral RNA output and fitness recovery in chimeric genomes, providing a basis for further investigation of this approach for improving the genetic stability of live attenuated IBV vaccines.

**Highlights:**

- CPER rescued infectious bronchitis virus H120 from eight cDNA fragments and a regulatory linker.
- Two viable IBV transcription-regulatory sequence circuits were generated by site-directed mutagenesis.
- TRS-1 recircuiting reduced viral RNA output, with partial recovery in chimeric genomes.
- TRS-2 recircuiting was associated with lower output in several chimeric backgrounds.
- TRS rewiring provides a framework for investigating TRS engineering in live IBV vaccine development.

## 1. Introduction

Infectious bronchitis virus (IBV), an avian gammacoronavirus, is a major pathogen of chickens and an important cause of economic losses in poultry production worldwide. IBV primarily infects the respiratory epithelium but can also involve the renal and reproductive systems, resulting in respiratory disease, nephritis, impaired egg production and quality, and reduced flock performance (Cavanagh, 2007; Najimudeen et al., 2020; Abozeid, 2023). The impact of IBV is further increased by secondary infections and the substantial genetic and antigenic diversity of circulating strains, which complicates vaccine matching and can limit cross-protection offered by live-attenuated IBV vaccines (Cavanagh, 2007; Jackwood, 2012; Valastro et al., 2016; Zhao et al., 2023).

Control of IBV relies heavily on vaccination, particularly live attenuated vaccines (LAVs), which can replicate at mucosal surfaces and stimulate protective immune responses. However, the biological properties that make LAVs effective also create an important evolutionary consideration. Vaccine viruses can replicate and circulate within poultry flocks and may undergo mutation and recombine with co-circulating IBV strains. Recombination is a prominent feature of coronavirus evolution and has contributed to the emergence of diverse IBV genotypes and phenotypes (Abolnik, 2015; Franzo et al., 2019; Marandino et al., 2023; Lu et al., 2024). These considerations have motivated strategies that not only attenuate vaccine viruses but also reduce their capacity to regain fitness following genetic exchange with co-circulating IBV strains.

The IBV genome is a non-segmented, positive-sense single-stranded RNA molecule of approximately 27.6 kb containing a 5′ untranslated region (UTR), a 5′ cap structure, a 3′ UTR, and a poly(A) tail. Approximately two-thirds of the genome comprises ORF 1, which contains the overlapping open reading frames ORF1a and ORF1b and encodes the polyproteins 1a and 1ab through ribosomal frameshifting. These polyproteins are processed into non-structural proteins that form the viral replication machinery, including the RNA-dependent RNA polymerase and viral proteases. The remainder of the genome encodes the structural proteins spike (S), membrane (M), envelope (E), and nucleocapsid (N), together with accessory proteins (Cavanagh, 2007; Jackwood, 2012). This compact genome organization is accompanied by complex regulation of viral RNA synthesis and gene expression.

A defining feature of coronavirus gene expression is discontinuous transcription, which is mediated by interactions between the leader transcription-regulatory sequence (TRS) and body TRSs located upstream of structural and accessory genes. During synthesis of negative-strand RNA, the viral polymerase can switch templates at compatible TRS elements, generating a nested set of subgenomic RNAs (Zúñiga et al., 2004; Sola et al., 2015). TRSs therefore represent important regulatory elements within the coronavirus genome. Because the template-switching processes involved in transcription are also mechanistically related to coronavirus recombination, alterations in TRS architecture provide a potential means of modifying viral gene expression and the functional compatibility of alternative TRS configurations. Previous studies have shown that manipulation of coronavirus transcriptional regulatory networks can alter viral fitness and constrain recovery following genetic exchange (Yount et al., 2006; Graham et al., 2018; Niu et al., 2023). However, whether this principle can be exploited in IBV to generate attenuated viruses with reduced tolerance for alternative TRS configurations remains poorly defined.

Reverse-genetics systems provide a direct means of testing such genome-engineering strategies and dissecting the genetic determinants of IBV biology. Several IBV reverse-genetics platforms have been developed, including targeted RNA recombination, vaccinia-virus-based systems, in vitro ligation of genomic cDNA fragments, bacterial artificial chromosome (BAC) approaches, and more recent assembly-based strategies (Casais et al., 2001; Zhou et al., 2013; Van Beurden et al., 2017a; Inayoshi et al., 2022; Bilotti et al., 2024). These approaches have enabled important advances in IBV molecular biology but can involve technically demanding workflows, large DNA constructs, multiple cloning or assembly steps, or specialized propagation systems. A flexible reverse-genetics platform that facilitates rapid reconstruction and iterative modification of the IBV genome would therefore be valuable for investigating cis-acting regulatory elements such as TRSs.

Circular polymerase extension reaction (CPER) provides a modular approach for assembling complete viral cDNA genomes from overlapping fragments and a synthetic regulatory linker. CPER has been successfully applied to the reconstruction and engineering of several positive-sense RNA viruses, including coronaviruses (Amarilla et al., 2021; Torii et al., 2021). Its fragment-based architecture is particularly suited to iterative genome engineering because individual genomic regions can be modified before full-genome assembly. However, CPER-based reconstruction had not previously been established for IBV H120, limiting its application as a rapid platform for systematic IBV genome engineering.

In this study, we established a CPER-based reverse-genetics platform for the IBV H120 vaccine strain to investigate the biological effects of TRS circuit rewiring. Alternative TRS configurations were engineered using endogenous body TRS motifs. Both configurations were successfully recovered and showed reduced quantitative polymerase chain reaction (qPCR)-derived viral output, but differed in the output profiles of chimeric genomes incorporating wild-type TRS elements. Overall, the engineered TRS configurations were associated with reduced viral RNA output, particularly in mixed TRS backgrounds, suggesting that TRS recircuiting may warrant further investigation as an approach for modifying IBV replication fitness in live-attenuated vaccine development.

## 2. Materials and methods

### 2.1. Virus, eggs, cells, and biosafety

The infectious bronchitis virus (IBV) H120 strain was propagated in 10-day-old specific-pathogen-free (SPF) embryonated chicken eggs by allantoic sac inoculation, as described previously (Guy, 2014). Briefly, eggs were inoculated with 300 µL of virus suspension at 10□ embryo infectious dose (EID)□□/mL and maintained at 37.5 °C and 60% relative humidity, with eggs turned four times daily. Depending on the experiment, allantoic fluid was harvested at 24, 48, or 72 h post-inoculation. The allantoic fluid was collected at 72 h post-inoculation, clarified by centrifugation at 2,500 revolutions per minute (rpm) for 5 min, aliquoted, and stored at −80 °C until further use. Primary chicken embryo fibroblasts (CEFs) were prepared from 9-day-old SPF chicken embryos and maintained in Dulbecco’s Modified Eagle medium (DMEM) (Gibco, Thermo Fisher Scientific, Waltham, MA, USA) supplemented with 5% fetal bovine serum (FBS) (Gibco, Thermo Fisher Scientific, Waltham, MA, USA), 1,000 U/mL penicillin, and 1 mg/mL streptomycin (Gibco, Thermo Fisher Scientific, Waltham, MA, USA) at 37 °C in a humidified incubator containing 5% CO, as described previously (Akram et al., 2020, 2023). All procedures involving infectious virus, embryonated eggs, and primary cells were performed in accordance with institutional biosafety and laboratory procedures [BT/IBPK/399/2020, dated: 30-11-2023)].

### 2.2. Viral RNA extraction and RT-qPCR-based quantification

Viral RNA was extracted from allantoic fluid or cell-culture supernatants using the Ribospin vRD Viral RNA Isolation Kit (GeneAll Biotechnology, Seoul, Korea) according to the manufacturer’s instructions and eluted in 50 µL of RNase-free water. Viral RNA quantification was performed using the GoTaq® 1-Step RT-qPCR (Promega, Madison, Wisconsin, USA) on a qTOWER³ G Real-Time PCR System (Analytik Jenna, Jena-Göschwitz, Germany). The assay targeted the conserved gene 1b region encoding the RNA-dependent RNA polymerase (RdRp) using primers IBV.RdRp.F41 (5′-CATGCAGTTTGTTGGAGATCCT-3′) and IBV. RdRp.R41 (5′-GTGACCTGGTTTTACCGTTTGA-3′) (Van Beurden et al., 2017a). Reaction setup and cycling conditions followed the manufacturer’s recommendations (Promega, Catalog No. A6020). For conversion of qPCR measurements to EID₅₀-equivalent values, an H120 standard curve was generated using virus preparations with known titres ranging from 10²·□to 10□·□EID₅₀/mL. Ct values were plotted against the corresponding log□□EID□□/mL values, and the resulting calibration relationship was used to estimate viral output in experimental samples (Supplementary Figure 1). Values are reported as qPCR-derived EID₅₀ equivalents/mL, representing viral RNA measurements calibrated against the infectious H120 standard.

### 2.3. Whole-genome sequencing and assembly of the H120 backbone

The H120 inoculum was subjected to Illumina paired-end whole-genome sequencing at Unipath Specialty Laboratory Limited, Ahmedabad, India. The resulting FASTQ files were processed and assembled in Geneious Prime (v. 2024.0.7). Paired-end reads were paired and quality-trimmed using BBDuk with adapter removal and a minimum quality threshold of Q30, followed by error correction and read normalization. The processed reads were mapped to the IBV H120 reference genome (FJ888351) using medium-sensitivity parameters to generate the consensus genome. The assembled sequence was inspected for genome completeness and integrity and used as the reference for subsequent CPER fragment design.

### 2.4. Design and amplification of CPER genome fragments

Eight overlapping cDNA fragments spanning the complete IBV H120 genome (GenBank accession PQ902092) were amplified using GoTaq® Long PCR Master Mix (Promega) with custom-designed primers (Table 1). The fragments ranged from approximately 3.3 to 3.7 kb and contained 49–70 bp terminal overlaps to facilitate CPER assembly. PCR reactions and cycling conditions were performed according to the manufacturer’s recommendations (Promega, Cat. No. M4021). Amplified products were purified using the Wizard® SV Gel and PCR Clean-Up System (Promega, Madison, Wisconsin, USA). For sequence verification and preparation of defined template fragments, PCR products were cloned into pGEM®-T Easy using a 3:1 insert-to-vector molar ratio, transformed into chemically competent STBL3 E. coli, and verified by colony PCR and Sanger sequencing where applicable.

**Table 1:**
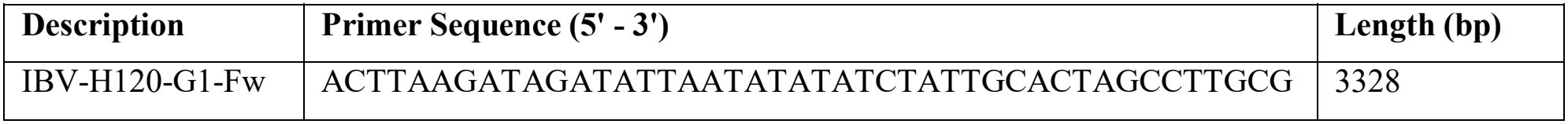
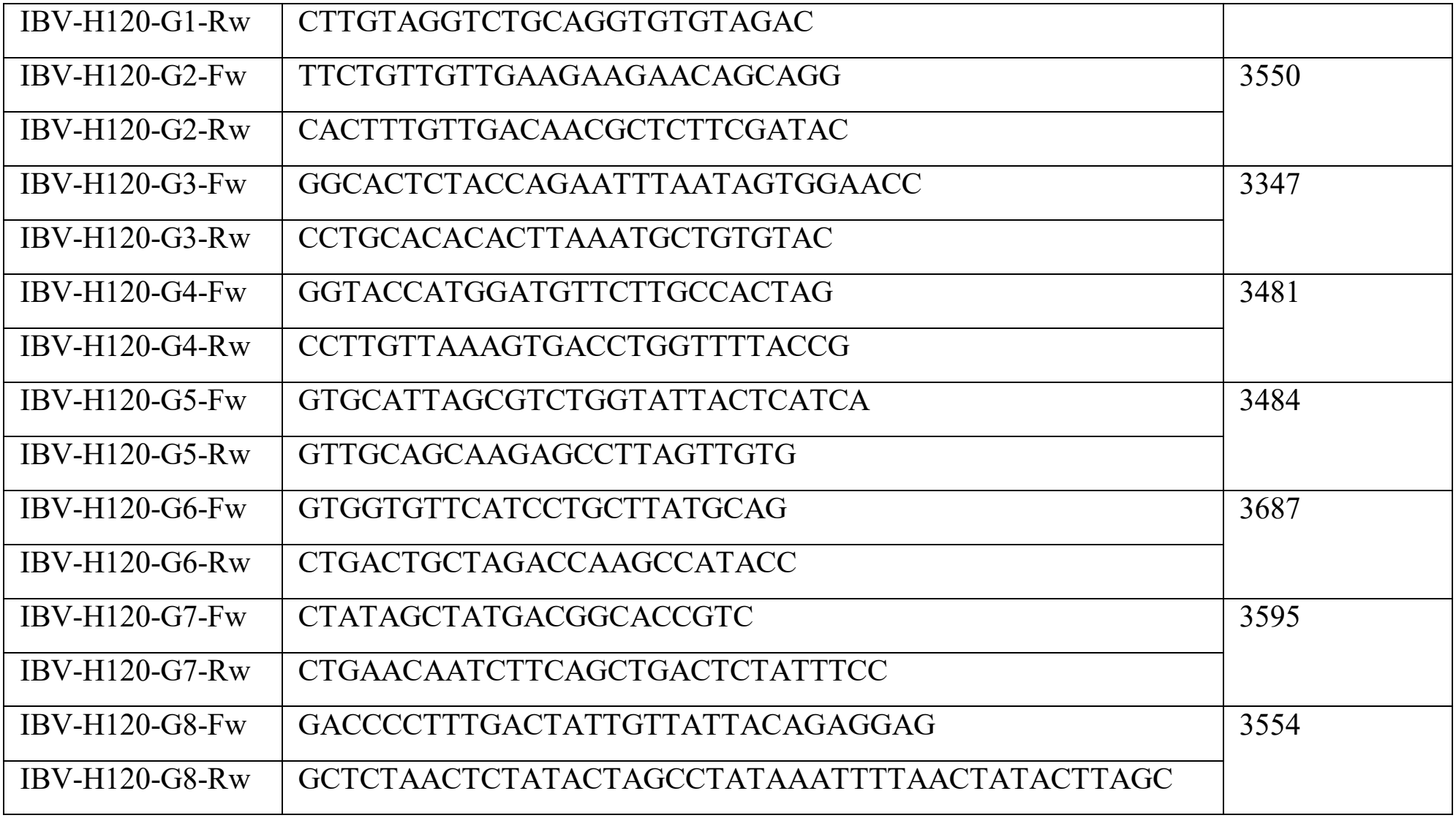
Primers used for amplification and construction of CPER fragments of the IBV H120 genome.

### 2.5. Synthetic regulatory linker and CPER assembly

A synthetic H120-specific UTR linker was designed and commercially synthesized (Biomatik, Cambridge, Ontario, Canada) to provide the regulatory elements required for intracellular transcription and to enable circularization of the CPER construct. The linker comprised the terminal 43 nt of the IBV 3′ UTR, SV40 polyadenylation signal, hepatitis delta virus ribozyme (HDVr), CMV promoter/enhancer, and terminal 40 nt of the IBV 5′ UTR. Complementary terminal sequences were incorporated to facilitate assembly with genome fragments 8 and 1. For CPER assembly, 0.1 pmol of each of the eight genomic fragments and the UTR linker were combined in a 50-µL reaction containing PrimeSTAR® GXL DNA Polymerase (TaKaRa Bio, Kusatsu, Shiga, Japan). The reaction was incubated at 98 °C for 2 min, followed by 30 cycles of 98 °C for 10 s, 55 °C for 15 s, and 68 °C for 25 min, with a final extension at 68 °C for 25 min. The resulting assembled products were subsequently used for recovery of recombinant IBVs.

### 2.6. Rescue of recombinant IBV

CPER products were transfected into primary CEFs by electroporation using a Gene Pulser Xcell Electroporation System (Bio-Rad Laboratories, Hercules, CA, USA). CEFs at approximately 80% confluence were washed twice with DPBS, detached with trypsin, and subsequently washed and resuspended in Opti-MEM (Gibco, Thermo Fisher Scientific, Waltham, MA, USA). For each electroporation, 800 µL of cell suspension was mixed with 25 µL of CPER product in a 4-mm cuvette and electroporated at 250 V for 5-ms using two pulses separated by a 50-ms interval. Following electroporation, cells were incubated at 37 °C for 48 h in DMEM containing 2% FBS. The culture material was then harvested and inoculated into 10-day-old SPF embryonated chicken eggs via the allantoic route as described previously previously (Guy, 2014). Following a 3-day incubation period, allantoic fluid containing rescued virus was harvested, confirmed by sequencing and stored at −80 °C until further analysis

### 2.7. TRS recircuiting and construction of chimeric TRS genomes

Analysis of the H120 genome identified two endogenous body TRS core motifs, 5′-CTTAACAA-3′ and 5′-CTGAACAA-3′, designated TRS-1 and TRS-2, respectively. TRS-1 was identified in the leader, ORF5, M, and N TRS regions, whereas TRS-2 was present upstream of S and ORF3/E. Site-directed mutagenesis was used to recircuit the TRS architecture by converting the S and ORF3/E TRSs to TRS-1 in the TRS-1 construct, and the ORF5, M, and N TRSs to TRS-2 in the TRS-2 construct. Mutagenesis primers were designed using the QuikChange® Primer Design tool (Table 2), and mutations were introduced using PrimeSTAR® high-fidelity polymerase (TaKaRa Bio, Kusatsu, Shiga, Japan). Following amplification, parental methylated plasmid templates were digested with DpnI, and the products were transformed into MultiShot™ Stbl3™ Chemically Competent E. coli Cells (Thermo Fisher Scientific, Waltham, MA, USA). Mutant constructs were confirmed by Sanger sequencing. To assess the compatibility of engineered and wild-type TRS configurations, chimeric genomes were generated by combining mutant and wild-type CPER fragments. Two TRS-1/wild-type chimeras (Ch1-a and Ch1-b) and six TRS-2/wild-type chimeras (Ch2-a–Ch2-f) were constructed and rescued using the CPER-based reverse-genetics system as described in the earlier section.

**Table 2:**
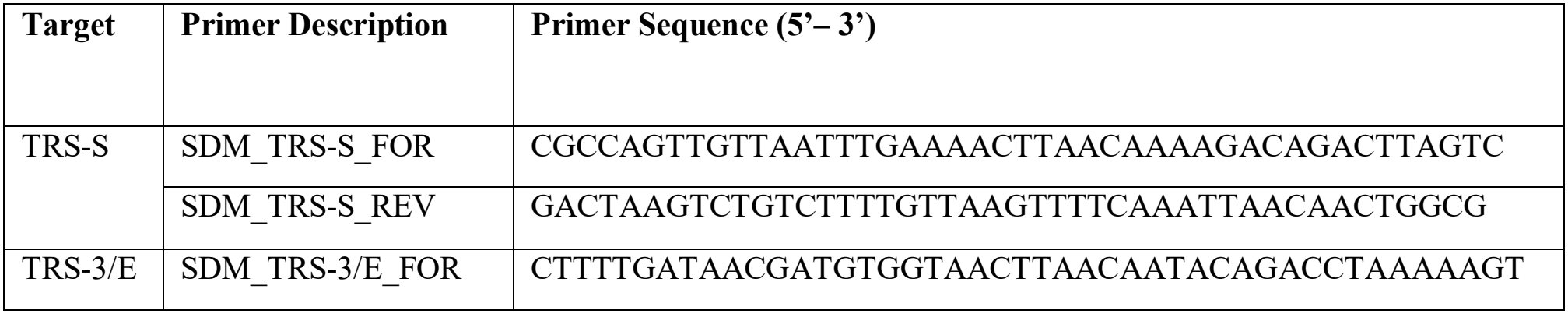
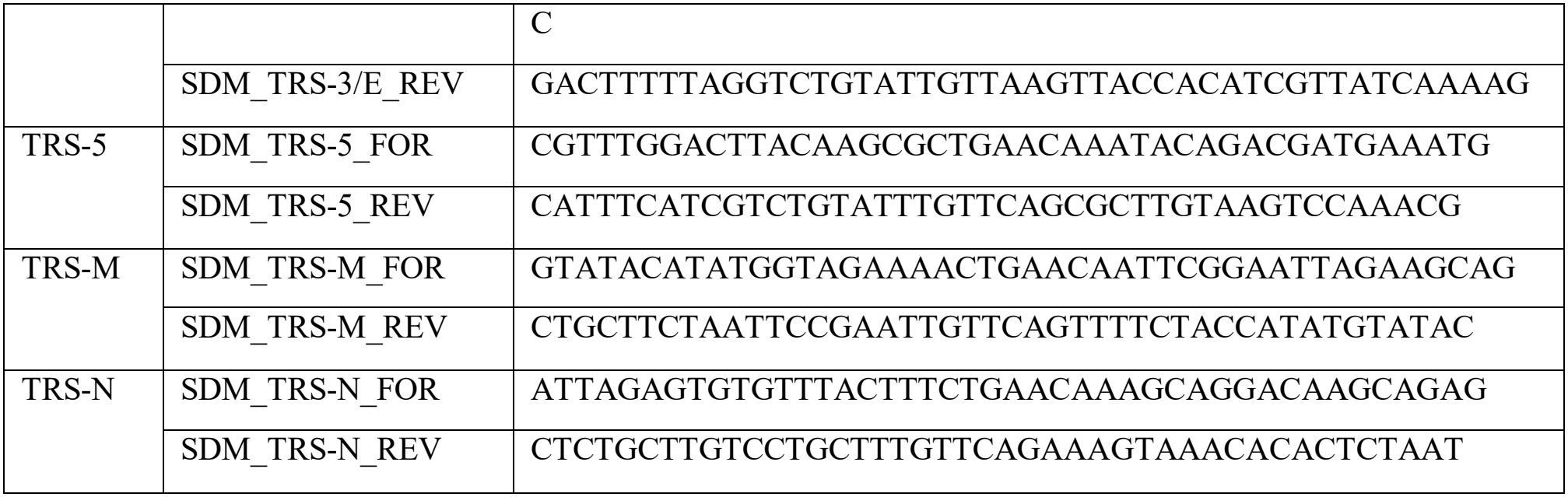
SDM Primers for the mutagenesis of TRS regions.

### 2.8. In ovo replication kinetics and embryo assessment

For in ovo replication analyses, 300 µL of virus inoculum was administered into the allantoic cavity of 10-day-old SPF embryonated chicken eggs. Parental H120 (pH120), CPER-rescued H120 (rH120), TRS mutants, and chimeric viruses were tested at the titres specified for each experiment. Allantoic fluid was collected at 24, 48, and 72 h post-inoculation (hpi) for replication-kinetic analyses, whereas endpoint comparisons were performed at 72 hpi. Viral RNA was extracted from allantoic fluid and quantified by one-step RT-qPCR, with viral titres expressed as qPCR-derived EID₅₀ equivalents/mL based on the H120 standard curve.

### 2.9. Statistical analysis

Statistical analyses were performed using GraphPad Prism 11.0 (GraphPad Software, Boston, MA, USA). Comparisons between two groups were performed using an unpaired, two-tailed Student’s *t*-test. For multiple-group comparisons, one-way analysis of variance (ANOVA) was followed by Dunnett’s multiple-comparisons test for Figures 4 and 5, or Šídák’s multiple-comparisons test for Figure 2, as appropriate. Statistical significance was defined as *P* < 0.05.

## 3. Results

### 3.1. Whole-genome characterization established the H120 backbone for reverse-genetics construction

Whole-genome sequencing of the IBV H120 yielded a complete 27,653-nt consensus genome following quality-controlled reference-guided assembly against the H120 reference genome FJ888351. The consensus retained the expected IBV genomic organization, comprising ORF1ab followed by the structural and accessory gene regions S, 3a/3b/E, M, 5a/5b, and N. The sequence was deposited in GenBank under accession number PQ902092 and subsequently used as the sequence-verified backbone for CPER assembly and targeted TRS engineering. A qPCR standard curve was generated from H120 standards covering 10^2.5 to 10^6.5 EID50/mL (Supplementary Figure 1). The calibrated assay was then used to express viral RNA output from eggs and rescue experiments as qPCR-derived EID50 equivalents.

### 3.2. CPER assembled the IBV genome from eight overlapping fragments and a regulatory linker

The 27.6-kb H120 genome was divided into eight overlapping cDNA fragments (G1–G8), ranging from 3,328 to 3,687 bp (Figure 1A). Agarose gel electrophoresis confirmed specific amplification of all eight fragments, with products at the expected sizes and no evident nonspecific amplification (Figure 1B). The fragments were combined with a 1,127-bp synthetic linker containing the terminal IBV 5′ and 3′ sequences, CMV enhancer/promoter, hepatitis delta virus ribozyme (HDVr), and SV40 polyadenylation signal (Figure 1C). The eight genome fragments and linker were subsequently assembled to generate the full-length H120 cDNA construct for downstream virus recovery (Figure 1D).

**Figure 1.**
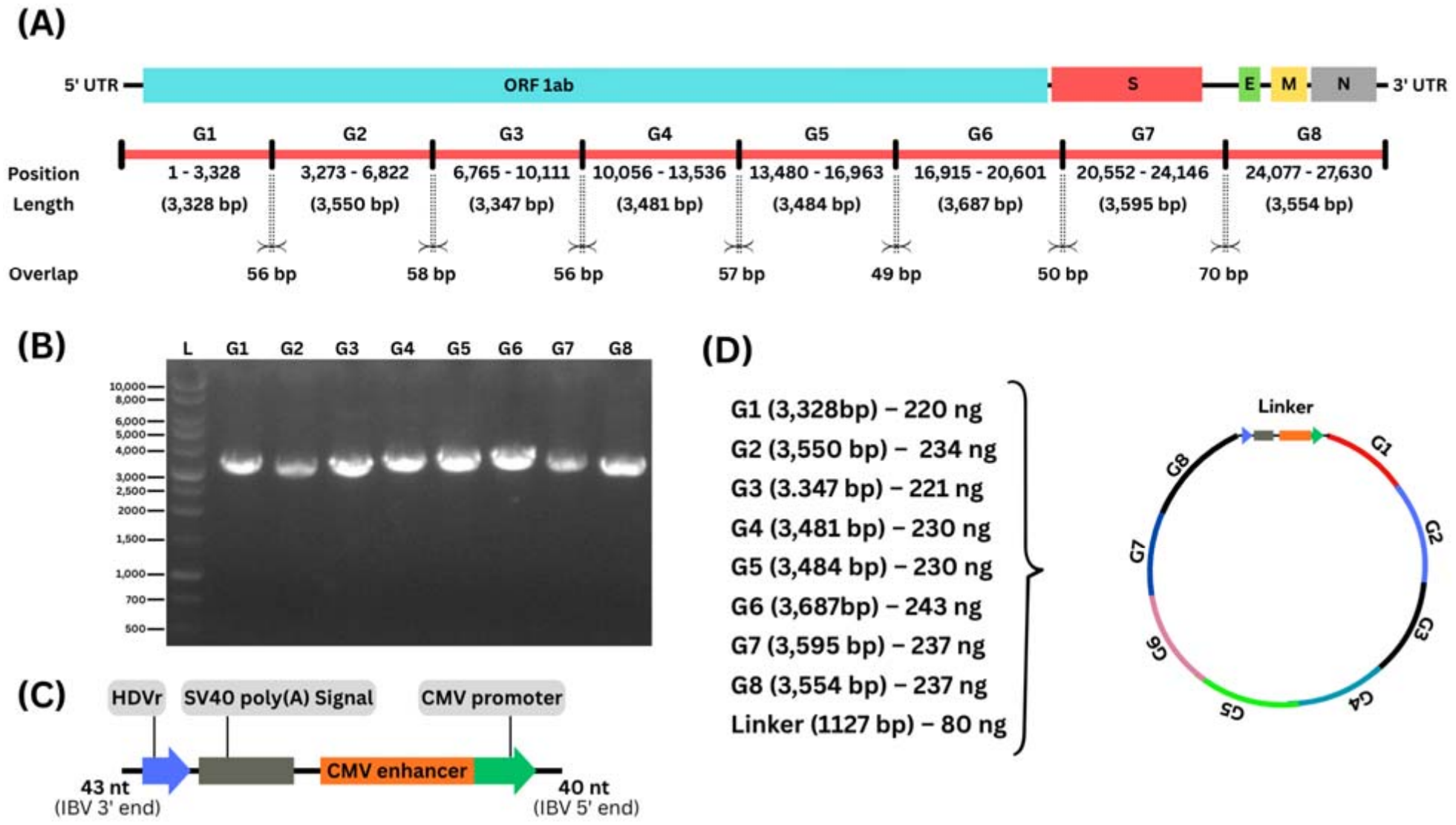
Design and experimental validation of the CPER-based reverse-genetics system for IBV H120. (A) Schematic representation of the IBV H120 genome and the eight overlapping amplicons (G1–G8) used for CPER assembly. The genome organization includes ORF1ab, spike (S), envelope (E), membrane (M), and nucleocapsid (N) genes, with the 5′ and 3′ untranslated regions (UTRs) indicated. Amplicon coordinates, lengths, and the corresponding overlap sizes between adjacent fragments are shown. (B) Agarose gel electrophoresis confirming amplification of the eight H120 genome fragments. L, DNA ladder; G1–G8, individual genome amplicons. The amplified products correspond to the expected sizes of approximately 3.3–3.7 kb. (C) Schematic structure of the synthetic linker used for CPER assembly, incorporating the IBV 3′ terminal sequence, hepatitis delta virus ribozyme (HDVr), SV40 polyadenylation signal, CMV enhancer/promoter, and IBV 5′ terminal sequence. (D) Amounts of purified genome fragments and linker used for CPER assembly. The eight genome fragments and linker were combined to generate the full-length H120 cDNA construct for recovery of infectious virus.

### 3.3. rH120 replicated comparably to pH120 in embryonated eggs

CPER products were electroporated into primary CEFs, and virus-containing supernatants were subsequently used to inoculate embryonated chicken eggs. Rescued virus was confirmed by RT-PCR and propagated in allantoic fluid. To determine whether CPER-mediated genome reconstruction affected viral replication, pH120 and rH120 were inoculated into embryonated eggs at equivalent input titres, and viral output was assessed at 24, 48, and 72 h post-inoculation. Both viruses exhibited progressive increases in viral titres over time. At 24 h, the mean titre of rH120 (4.48 ± 0.48 log□□ EID□□ equivalents/mL) was slightly higher than that of pH120 (4.40 ± 0.78 log□□ EID□□ equivalents/mL). At 48 h, pH120 showed a marginally higher mean titre (5.20 ± 0.30 log□□ EID□□ equivalents/mL) than rH120 (5.05 ± 0.34 log□□ EID□□ equivalents/mL). By 72 h, both viruses reached their highest titres, with mean values of 6.92 ± 0.07 and 6.73 ± 0.36 log□□ EID□□ equivalents/mL for pH120 and rH120, respectively. However, no statistically significant differences in viral titres were observed between the two groups at any of the three time points (P > 0.05). Overall, both viruses demonstrated increasing replication titres over the observation period, with relatively similar replication profiles, suggesting that CPER-mediated genome reconstruction did not markedly impair the productive replication of H120 in embryonated eggs.

### 3.4. Two endogenous TRS motifs were used to rewire the IBV transcription circuit

Analysis of the H120 genome identified two distinct body TRS core motifs. The 5′-CTTAACAA-3′ motif was present in the leader, ORF5, M, and N TRS contexts and was designated TRS-1, whereas the 5′-CTGAACAA-3′ motif occurred in the S and ORF3/E TRS contexts and was designated TRS-2 (Figure 3A). To generate alternative TRS circuits, the native body TRSs were selectively exchanged between these two endogenous motifs. In the TRS-1 mutant, the S and ORF3/E TRSs were converted from TRS-2 to TRS-1, resulting in a genome in which these sites carried the 5′-CTTAACAA-3′ motif (Figure 3B). Conversely, in the TRS-2 mutant, the ORF5, M, and N TRSs were converted from TRS-1 to TRS-2, replacing the native 5′-CTTAACAA-3′ motif with 5′-CTGAACAA-3′ at these positions (Figure 3C). The engineered TRS substitutions were introduced by site-directed mutagenesis and verified by Sanger sequencing. Both modified infectious cDNA genomes were subsequently assembled using the CPER platform, and infectious TRS-1 and TRS-2 viruses were successfully rescued in CEFs and propagated in embryonated eggs.

**Figure 2.**
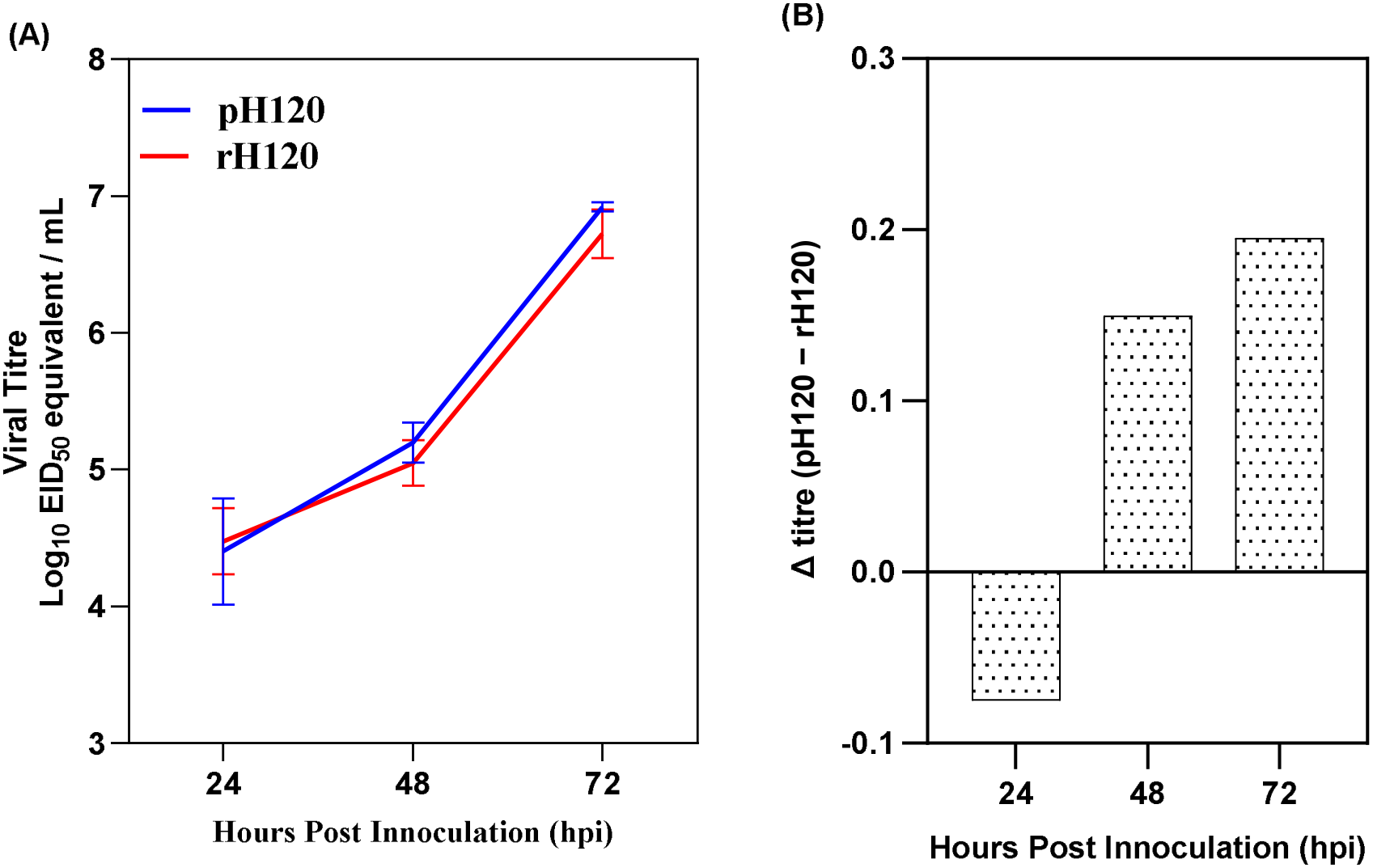
rH120 exhibits replication kinetics comparable to pH120 in embryonated chicken eggs. (A) Replication kinetics of pH120 and rH120 following inoculation of 10-day-old embryonated chicken eggs. Viral titres were determined from allantoic fluid at 24, 48, and 72 h post-inoculation and expressed as log EID equivalents/mL. Error bars represent SEM, with n = 4 replicates at each time point. Statistical analysis was performed using one-way ANOVA followed by Šídák’s multiple comparisons test. (B) Difference in viral titre between rH120 and pH120 at each time point (Δ titre = rH120 − pH120). Negative values indicate lower titre of the rH120 relative to pH120, whereas positive values indicate higher titre.

**Figure 3.**
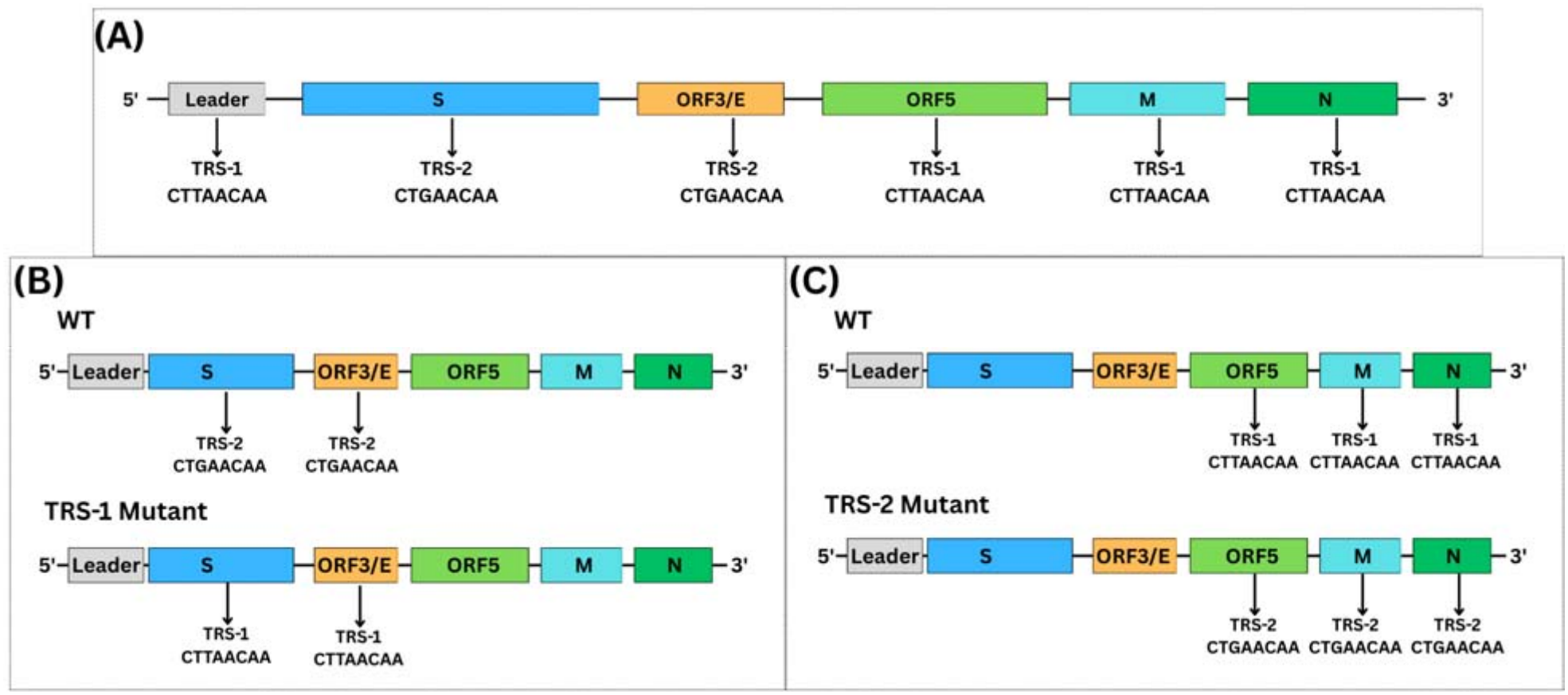
Engineering of alternative TRS circuits in the IBV H120 genome. (A) Schematic representation of the endogenous TRS organization in H120, showing the two identified body TRS core motifs: TRS-1 (5′-CTTAACAA-3′) and TRS-2 (5′-CTGAACAA-3′), and their distribution across the indicated genomic contexts. (B) Design of the TRS-1 mutant. The native TRS-2 motifs associated with the S and ORF3/E regions were converted to the TRS-1 motif (5′-CTTAACAA-3′). (C) Design of the TRS-2 mutant. The native TRS-1 motifs associated with ORF5, M, and N were converted to the TRS-2 motif (5′-CTGAACAA-3′). Both recircuited genomes were generated by site-directed mutagenesis and subsequently assembled and rescued using the CPER-based reverse-genetics platform.

### 3.5. TRS-1 reduced viral RNA output but permitted partial recovery in chimeric genomes

The TRS-1 mutant remained replication competent but exhibited significantly reduced replication relative to pH120. At 72 h post-inoculation, the TRS-1 mutant reached a mean titre of approximately 10□·□EID₅₀ equivalents/mL, compared with 10□·¹ EID₅₀ equivalents/mL for pH120, corresponding to an estimated 45.4% reduction in replication (P < 0.001; Figure 4B).

**Figure 4.**
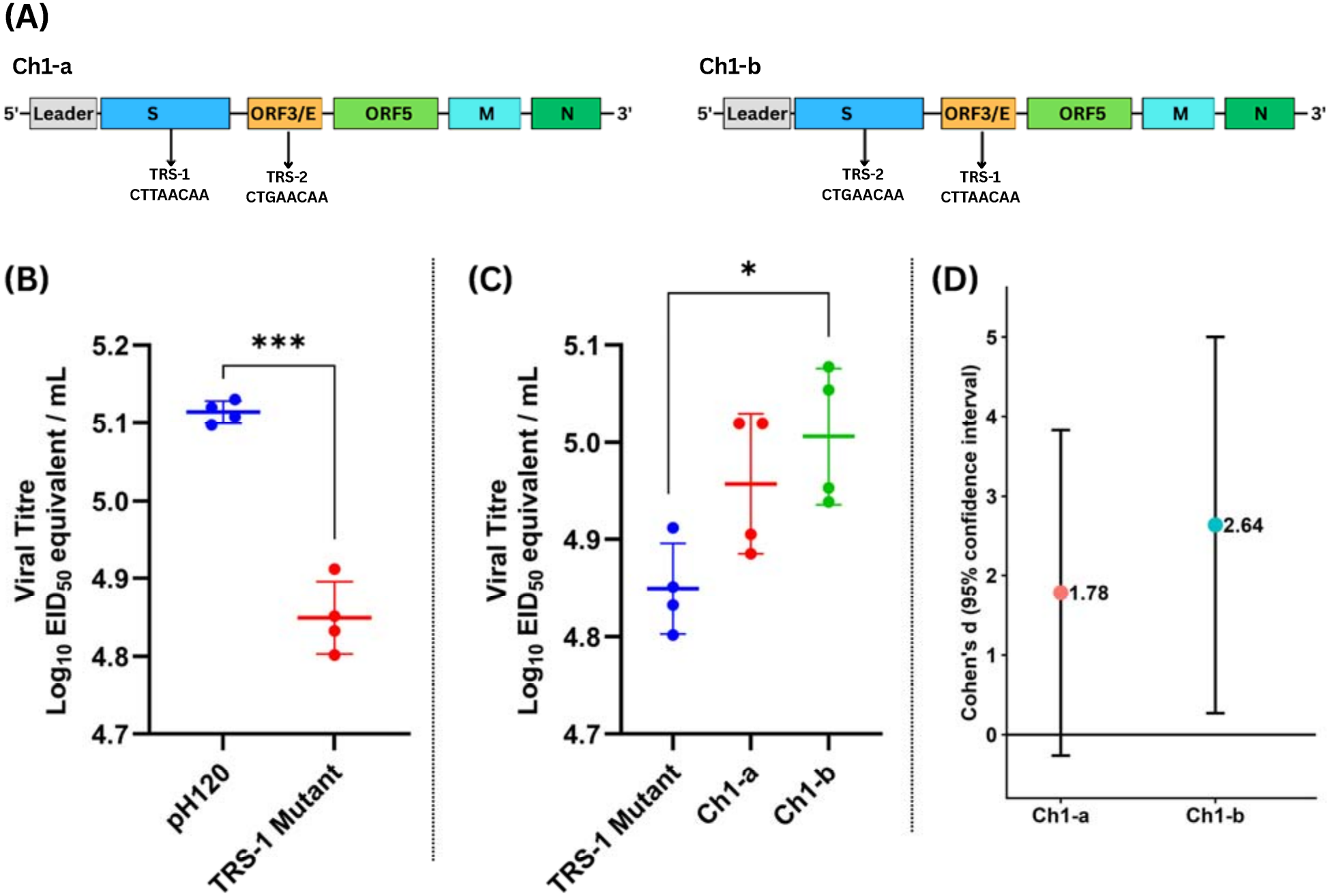
TRS-1 recircuiting reduces viral RNA output, with partial recovery in chimeric genomes. (A) Schematic representation of the TRS configurations in the TRS-1 mutant and the chimeric viruses Ch1-a and Ch1-b. Ch1-a and Ch1-b contain different combinations of TRS-1 and TRS-2 elements within the S and ORF3/E regions. (B) Replication of pH120 and the TRS-1 mutant in 10-day-old embryonated chicken eggs at 72 h post-inoculation. The TRS-1 mutant exhibited significantly reduced viral titre relative to pH120. Statistical significance was assessed using an unpaired two-tailed Student’s t-test. (C) Replication of the TRS-1 mutant and chimeric viruses Ch1-a and Ch1-b at 72 h post-inoculation. Differences among groups were evaluated by one-way ANOVA followed by Dunnet’s multiple-comparisons test. Bars represent mean viral titre ± SD, with n = 4 replicates per group; individual data points are shown. Asterisks indicate statistical significance (P < 0.05, *P < 0.01, **P < 0.001). (D) Effect-size analysis of TRS-1 Chimeras relative to the TRS-1 mutant, expressed as Cohen’s d with 95% confidence intervals. Positive values indicate higher viral titres, whereas horizontal line indicates zero effect.

To determine whether reintroduction of wild-type TRS elements could restore replication fitness in the TRS-1 background, two chimeric viruses, Ch1-a and Ch1-b, were generated with distinct combinations of TRS-1 and TRS-2 elements (Figure 4A). Both chimeric viruses exhibited higher replication titres than the TRS-1 mutant. The replication deficit relative to pH120 decreased from 45.4% for the TRS-1 mutant to 29.6% for Ch1-a and 21.3% for Ch1-b (Figure 4C). Ch1-b showed a statistically significant increase in titre relative to the TRS-1 mutant (P < 0.01), whereas the increase observed for Ch1-a was not statistically significant.

Effect-size analysis further supported the magnitude of fitness recovery, with Cohen’s d values of 1.78 for Ch1-a versus TRS-1 and 2.64 for Ch1-b versus TRS-1, indicating large differences in replication between the TRS-1 mutant and the chimeric viruses. Together, these findings indicate that TRS-1 recircuiting was associated with reduced viral RNA output, whereas reintroduction of selected wild-type TRS elements permitted partial recovery, with the greatest recovery observed in Ch1-b.

### 3.6. TRS-2 was associated with reduced viral RNA output in several chimeric genomes

The TRS-2 mutant remained replication competent but exhibited significantly reduced replication relative to the virus control. At 72 h post-inoculation, the TRS-2 mutant reached a mean titre of approximately 10□·□ EID₅₀ equivalents/mL, compared with approximately 10□·□ EID₅₀ equivalents/mL for the virus control, corresponding to an estimated 50% reduction in replication (Figure 5B). Six TRS-2/wild-type chimeric viruses (Ch2-a through Ch2-f) were subsequently generated to determine whether incorporation of wild-type TRS elements could restore replication fitness or further impair replication (Figure 5A). Four chimeras—Ch2-a, Ch2-b, Ch2-c, and Ch2-f—exhibited lower titres than TRS-2, corresponding to reductions of 40.6%, 53.5%, 8.8%, and 17.5%, respectively. Ch2-a and Ch2-b showed significantly lower titres than TRS-2 (P = 0.0174 and P = 0.0004, respectively), whereas Ch2-e exhibited a significantly higher titre than TRS-2 (P < 0.0001). Differences between TRS-2 and Ch2-c, Ch2-d, and Ch2-f were not significant (P = 0.9547, 0.0858, and 0.7294, respectively) (Figure 5C). Together, these findings show that, unlike the TRS-1 circuit, incorporation of wild-type TRS elements into the TRS-2 background predominantly impaired rather than restored replication, consistent with a reduced replication fitness.

**Figure 5.**
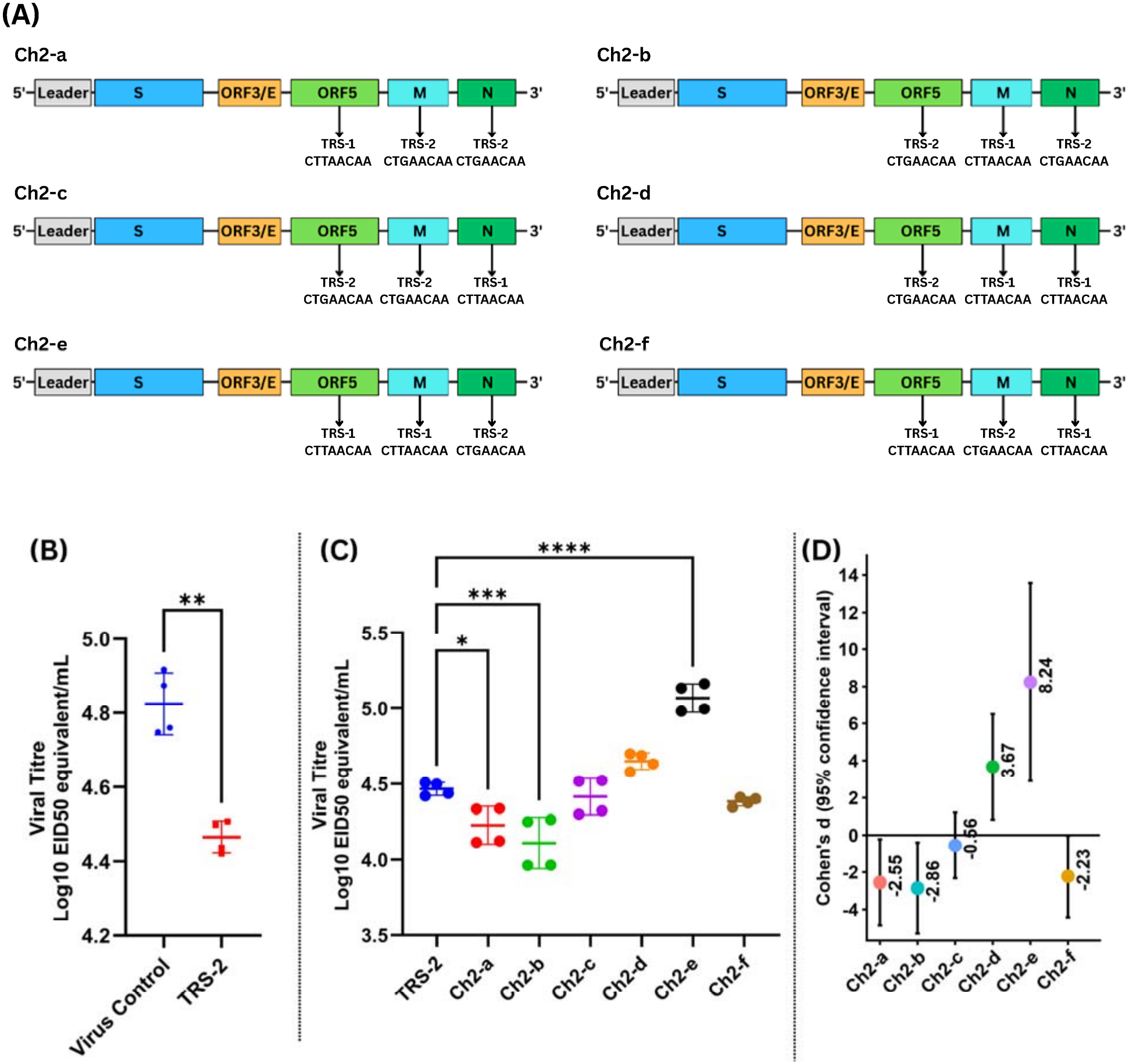
TRS-2 recircuiting reduces viral RNA output in chimeric genomes. (A) Schematic representation of the six TRS-2/wild-type chimeric genomes (Ch2-a through Ch2-f), showing the TRS configurations at the ORF5, M, and N loci. TRS-1 and TRS-2 correspond to the core motifs 5′-CTTAACAA-3′ and 5′-CTGAACAA-3′, respectively. (B) Viral replication of pH120 (virus control) and the TRS-2 mutant at 72 h post-inoculation. The TRS-2 mutant exhibited significantly reduced viral titre relative to the virus control. Statistical significance was assessed using an unpaired two-tailed Student’s t-test. (C) Viral titres of the TRS-2 mutant and chimeric viruses Ch2-a through Ch2-f at 72 h post-inoculation. Differences among groups were evaluated using one-way ANOVA followed by Dunnet’s multiple-comparisons test. Bars represent mean viral titre ± SD, with n = 4 replicates per group; individual data points are shown. Asterisks indicate statistical significance (P < 0.05, *P < 0.01, **P < 0.001, ***P < 0.0001). (D) Effect-size analysis of TRS-2 Chimeras relative to the TRS-2 mutant, expressed as Cohen’s d with 95% confidence intervals. Positive values indicate higher viral titres, negative values indicate lower viral titres whereas horizontal line indicates zero effect.

### 3.7. The reduction in viral RNA output associated with TRS-2 persisted throughout the replication time course

As TRS-2 was associated with the most pronounced reduction in viral RNA output among the engineered chimeric viruses, its replication kinetics were compared with those of rH120 in embryonated eggs. rH120 increased from approximately 10□·□ EID₅₀ equivalents/mL at 24 h to 10□·□² EID₅₀ equivalents/mL at 72 h post-inoculation (Figure 6A). In contrast, the TRS-2 mutant remained consistently lower, with mean titres of approximately 10□·□□, 10□·□², and 10□·□¹ EID₅₀ equivalents/mL at 24, 48, and 72 h, respectively. The difference in mean titre between rH120 and the TRS-2 mutant was 0.315, 0.483, and 0.513 log□□ units at 24, 48, and 72 h, respectively (Figure 6B). When expressed on the linear titre scale, these differences corresponded to estimated reductions of 51.6%, 67.1%, and 69.3%, respectively, relative to rH120. Thus, the difference in viral RNA output between the two viruses increased over the observation period rather than narrowning (P > 0.05), with the TRS-2 mutant remaining substantially lower at 72 h post-inoculation.

**Figure 6.**
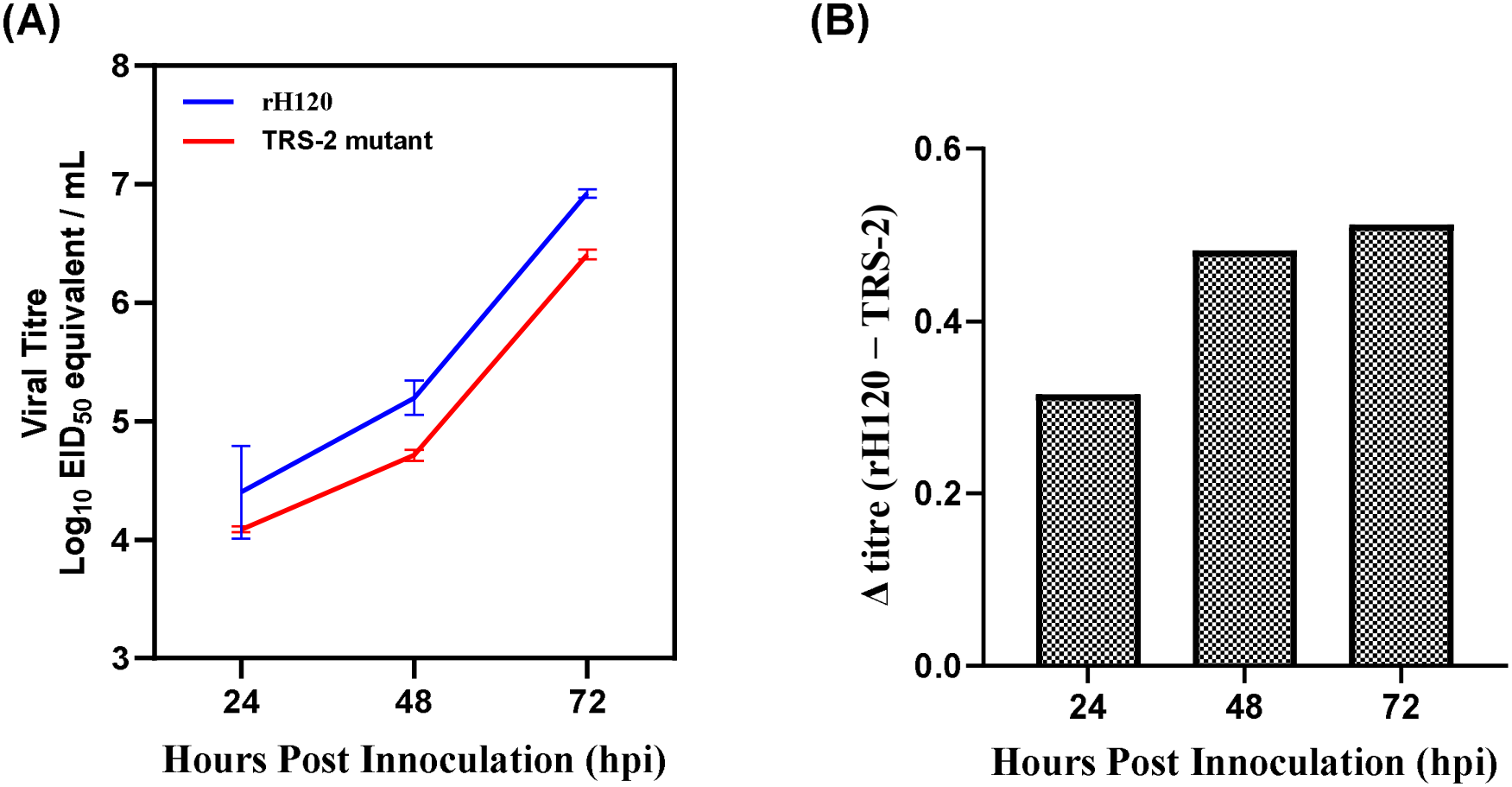
TRS-2-associated reduction in viral RNA output persisted but narrowed over time. (A) Replication kinetics of rH120 and the TRS-2 mutant in embryonated chicken eggs following equivalent-dose inoculation. Viral titres were determined at 24, 48, and 72 h post-inoculation and expressed as log□□ EID□□ equivalents/mL. Error bars represent SEM, with n = 4 replicates at each time point. Statistical analysis was performed using one-way ANOVA followed by Šídák’s multiple comparisons test. (B) Difference in viral titre between rH120 and TRS-2 mutant (Δ titre = rH120 − TRS-2 mutant) at each time point.

## 4. Discussion

This study establishes a CPER-based reverse-genetics platform for the IBV H120 vaccine strain and demonstrates that targeted rewiring of transcription-regulatory sequences (TRSs) can alter viral replication fitness and the outcome of mixed TRS configurations. The central finding is that the two endogenous TRS circuits examined here were not functionally equivalent. Both recircuited viruses remained replication competent but showed reduced viral RNA output relative to the control virus, whereas their responses to reintroduction of wild-type TRS elements differed markedly. TRS-1 recircuiting was associated with a moderate reduction in viral RNA output, with partial recovery in chimeric genomes. In contrast, the reduction associated with TRS-2 persisted throughout the replication time course and was accompanied by lower viral RNA output in several mixed-TRS backgrounds. These findings indicate that the architecture of the TRS network can influence not only baseline replication but also the capacity of modified genomes to tolerate alternative TRS configurations.

An important practical outcome of the study is the establishment of CPER for reconstruction and engineering of the H120 genome. CPER has previously been employed for the recovery and genetic manipulation of diverse RNA viruses, including flaviviruses and SARS-CoV-2, demonstrating its utility as a reverse-genetics platform (Torii et al., 2021; Dong et al., 2023; Liu and Gack, 2023). In this study, the complete H120 genome was reconstructed from eight overlapping cDNA fragments and a synthetic regulatory linker, and rH120 virus displayed replication kinetics comparable to pH120 in embryonated eggs. This provides a useful foundation for systematic manipulation of IBV genomes without requiring modification of the overall genome organization. Previous IBV reverse-genetics approaches have included vaccinia-virus-based systems, bacterial artificial chromosome platforms, targeted RNA recombination, and other multistep assembly strategies (Casais et al., 2001; Zhou et al., 2013; Van Beurden et al., 2017b; Inayoshi et al., 2022; Bilotti et al., 2024). The present results extend these approaches by demonstrating that CPER can support recovery of a genetically defined H120 backbone and can be applied to iterative engineering of cis-acting regulatory elements. The comparable replication of rH120 and pH120 also provides an important control, indicating that the reconstruction procedure itself did not produce an obvious replication defect.

The comparison between the TRS-1 and TRS-2 circuits provides the principal biological insight of the study. Coronavirus TRSs are central to discontinuous transcription and therefore represent important determinants of subgenomic RNA production (Zúñiga et al., 2004; Sola et al., 2015; Malone et al., 2022). In the present study, conversion of the selected body TRSs to the CTTAACAA-based TRS-1 configuration resulted in a replication-competent virus with approximately 45% lower viral RNA output than the control at the endpoint. Importantly, incorporation of wild-type TRS elements into this background permitted partial recovery of viral RNA output, reducing the replication deficit in both Ch1-a and Ch1-b, with the stronger recovery observed for Ch1-b. Thus, TRS-1 recircuiting was associated with reduced viral RNA output but showed partial recovery following reintroduction of selected wild-type TRS elements. This distinction is relevant when considering TRS engineering as an attenuation strategy: attenuation alone does not necessarily imply that the modified circuit will strongly constrain subsequent fitness recovery.

The TRS-2 circuit showed a distinct phenotype. The TRS-2 mutant exhibited approximately 50% lower viral RNA output than the control, and this reduction remained evident at 24, 48, and 72 h post-inoculation. Although the difference between TRS-2 and rH120 narrowed over time, TRS-2 remained below the rH120 virus at the final time point. More importantly, four of six TRS-2/wild-type chimeras replicated below the TRS-2 parent, including Ch2-a and Ch2-b, which showed statistically significant reductions, whereas only Ch2-d and Ch2-e exceeded the TRS-2 phenotype. This pattern contrasts with the TRS-1 chimeras and suggests that the TRS-2 configuration has a a different pattern of viral RNA output across mixed-TRS backgrounds.

An important consideration in interpreting the engineered TRS phenotypes is that the introduced TRS substitutions were associated with premature termination codons in the corresponding coding regions. The modification involving the S/ORF3-E TRS region resulted in a nine-amino-acid C-terminal truncation of the spike (S) protein, whereas the modification involving the ORF5/M/N TRS region resulted in a 35-amino-acid C-terminal truncation of the 1ab polyprotein. Thus, the phenotypes observed for the recircuited viruses may reflect combined effects of altered TRS architecture and the resulting protein truncations. This distinction is particularly important because viral output in the present study was estimated by RT-qPCR and therefore primarily reflects viral RNA abundance rather than directly measured infectious progeny. Consequently, the current data do not allow the relative contributions of altered TRS-dependent transcription, protein truncation, and infectious-virus production to be resolved. Future studies should therefore separate these effects by introducing synonymous TRS substitutions that preserve the encoded protein sequence, together with direct infectious-virus titration and characterization of the affected viral proteins. Analysis of subgenomic RNA abundance and leader–body junction usage would further determine whether the observed phenotypes arise from altered transcriptional regulation.

The basis of this differential compatibility remains to be established. One possibility is that changing multiple body TRSs alters the balance of transcriptional interactions among the leader and body TRSs, such that particular combinations of engineered and wild-type elements become less efficient in supporting productive replication. Altered TRS pairing could influence the production or relative abundance of subgenomic RNAs, RNA secondary structures, or the organization of the transcriptional program. These possibilities are consistent with the established role of TRSs in coronavirus transcription and with previous studies showing that modification of coronavirus transcriptional regulatory networks can affect viral fitness (Yount et al., 2006; Graham et al., 2018; Niu et al., 2023). However, the present study did not directly measure subgenomic RNA abundance or leader–body junction usage. Therefore, the reduced viral RNA output observed in chimeric genomes is consistent with TRS-associated differences in replication fitness, rather than providing direct evidence of recombination inhibition.

The time-course experiment further supports a sustained reduction in viral RNA output associated with TRS-2. Following equivalent-dose inoculation, rH120 showed a progressive increase in viral RNA output, whereas the TRS-2 mutant remained consistently lower throughout the observation period. The difference between the viruses became more pronounced over time, indicating that the reduction associated with TRS-2 was not overcome as infection progressed. Nevertheless, the continued increase in TRS-2 RNA output suggests that the mutation does not completely prevent viral amplification. Rather, it imposes a sustained restriction on viral RNA output while preserving detectable amplification, a feature that may warrant further investigation in the context of live-attenuated vaccine development.

These observations are consistent with reduced biological impact of the TRS-2 virus in the embryonated-egg model, but they should not be considered a direct measure of pathogenicity or vaccine safety. Evaluation of the vaccine potential of the TRS-2 backbone will require studies in chickens addressing clinical signs, tracheal ciliostasis, tissue distribution, shedding, transmission, genetic stability during passage, immune responses, and protection against homologous and heterologous challenge.

Several limitations define the scope of the present findings. First, viral output was quantified using qPCR-derived EID50 equivalents calibrated against an H120 standard curve rather than direct infectious titres. The measurements therefore provide a standardized estimate of viral output but do not independently resolve infectious from non-infectious particles. Second, the chimeric experiments were designed to examine the fitness consequences of combining engineered and wild-type TRS configurations; they did not directly measure recombination frequency. Consequently, the lower replication of TRS-2 chimeras should not be interpreted as definitive evidence that TRS-2 reduces recombination. Direct measurement of recombination would require co-infection and passage experiments followed by sequencing of recombinant genomes and TRS junctions. Third, the study did not quantify individual subgenomic RNAs or map leader–body junction usage. Such analyses would be particularly informative for determining whether the distinct phenotypes of TRS-1 and TRS-2 arise from differences in transcriptional efficiency or altered compatibility among individual TRS elements. These limitations are also consistent with the gaps identified in the current manuscript.

Overall, the findings highlight two important aspects of IBV genome engineering. First, CPER provides a practical platform for the reconstruction and targeted engineering of the IBV H120 genome. Second, TRS architecture can be modified to alter viral RNA output, with distinct outcomes across TRS configurations. TRS-1 permitted partial recovery of viral RNA output following the reintroduction of selected wild-type elements, whereas TRS-2 was associated with a more pronounced reduction in output in mixed-TRS backgrounds. The TRS-2-associated reduction persisted throughout the measured time course, although the difference from the control narrowed over time. Thus, TRS-2 warrants further investigation as a potential approach to modifying IBV replication fitness, but the current data do not yet establish recombination resistance or vaccine safety. The most informative next steps are to determine the stability of the engineered TRS configurations during serial passage, characterize subgenomic RNA and leader–body junction profiles, directly quantify recombination frequencies, and evaluate replication, shedding, transmission, safety, and protective efficacy in chickens. If these studies confirm the phenotypes observed here, TRS recircuiting could provide a rational framework for developing IBV live-attenuated vaccine backbones with distinct fitness outcomes in mixed-TRS backgrounds.

## 5. Conclusions

A CPER-based reverse-genetics platform was developed for IBV H120 and used to modify selected body TRS circuits. The rH120 showed viral RNA output comparable to pH120, supporting the functionality of the platform. TRS-1 recircuiting reduced viral RNA output but permitted partial recovery in TRS-1/wild-type chimeras. TRS-2 recircuiting was associated with a more persistent reduction in viral RNA output and lower output in several mixed-TRS backgrounds. These findings highlight the influence of TRS configuration on IBV viral RNA output and provide a basis for further investigation of TRS recircuiting in avian coronavirus genome engineering and vaccine development.

## Declarations

### Ethics and Institutional Biosafety approval

All the experiments involving rescue of chimeric viruses were approved by the Institutional Biosafety Committee under IBKP UAC No: SHERDVAC16236. All experiments were approved by Institutional Animal Ethics Committee of SKUAST-K (1809/GO/ReBi-S/Re-L/2015/CCSEA), and this study did not involve the use of live animals.

### Data availability

The complete IBV H120 genome generated in this study is available in GenBank under accession number PQ902092. The raw sequencing data generated during this study are available in the NCBI Sequence Read Archive under BioProject accession number PRJNA1574367.

### CRediT authorship contribution statement

NS: Conceptualization and funding acquisition, Methodology, Investigation, Original draft Formal analysis, Writing – original draft. IG: Methodology, Investigation, Validation, Original Draft, Revisions, Analysis. AH: Formal analysis, Visualization. EH: Resources. RAS: Resources. MAF: Supervision, Resources, Writing – review and editing.

