## Supplementary material for "Rewiring transcription-regulatory sequence circuits constrains fitness recovery in a CPER-rescued infectious bronchitis virus"

- **Supplementary Figure 1:** H120 reference virus standard curve for estimating qPCR-derived EID₅₀-equivalent viral titres. Reference samples with known titres ranging from 2.5 to 6.5 log₁₀ EID₅₀/mL were analysed by RT-qPCR targeting the IBV RdRp gene. Mean Ct values from two samples per titre, each in triplicate, were plotted against the corresponding log₁₀ viral titres. Linear regression yielded an R² value of 0.98.

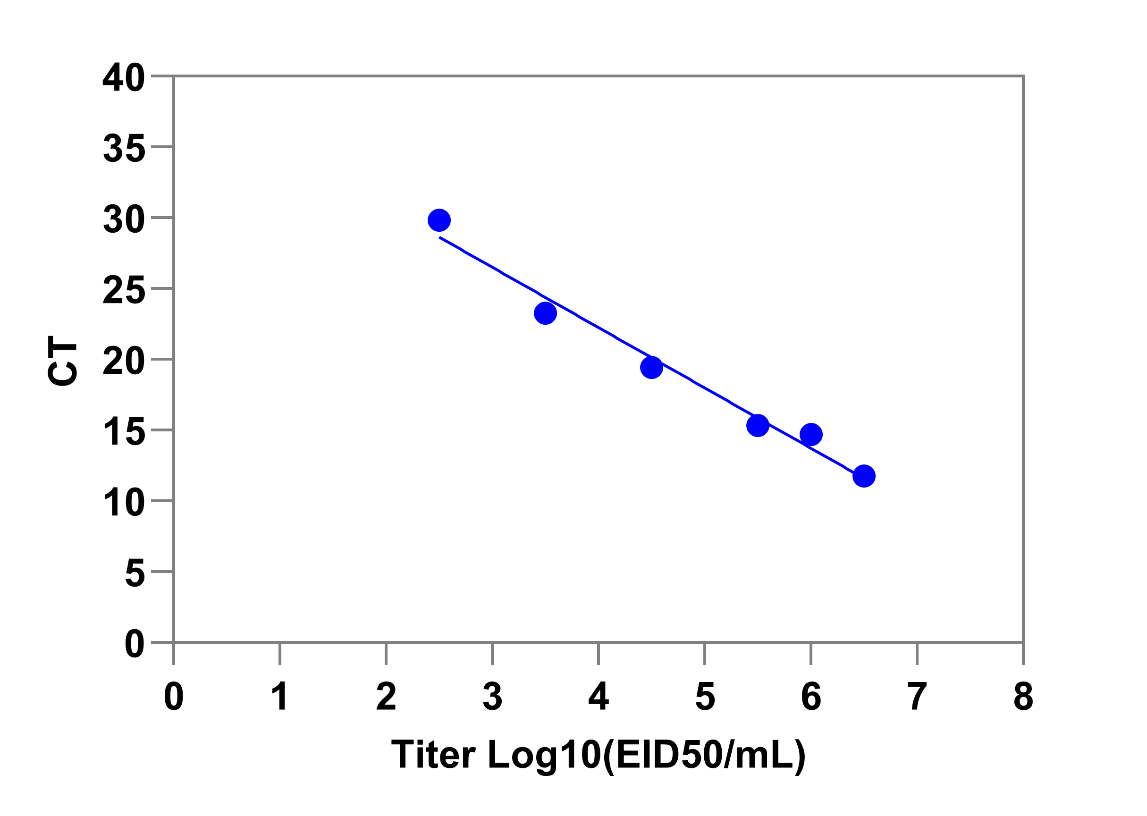

**Supplementary; Sequence of the UTR Linker (5’-3’)**

>UTR-Linker

GGCTAAGTATAGTTAAAATTTATAGGCTAGTATAGAGTTAGAGCAAAAAAAAAAAAAAAAAAAAAAAAAAAAAAAAGGGTCGGCATGGCATCTCCACCTCCTCGCGGTCCGACCTGGGCATCCGAAGGAGGACGTACGTCCACTCGGATGGCTAAGGGAGAGCCACTTTTCTCTCGATTCTCTATCGGAATCTAGGGAGCTCGGATCCAGACATGATAAGATACATTGATGAGTTTGGACAAACCACAACTAGAATGCAGTGAAAAAAATGCTTTATTTGTGAAATTTGTGATGCTATTGCTTTATTTGTAACCATTATAAGCTGCAATAAACAAGTTAACAACAACAATTGCTCGAGGGGGGGCCCGCTTGAAGCTGTCCCTGATGGTCGTCATCTACCTGCCTGGACAGCATGGCCTGCAACGCGGGCATCCCGATGCCGCCGGAAGCGAGAAGAATCATAATGGGGAAGGCCATCCAGCCTCGCGTCGGCGCTTAAGACATTGATTATTGACTAGTTATTAATAGTAATCAATTACGGGGTCATTAGTTCATAGCCCATATATGGAGTTCCGCGTTACATAACTTACGGTAAATGGCCCGCCTGGCTGACCGCCCAACGACCCCCGCCCATTGACGTCAATAATGACGTATGTTCCCATAGTAACGCCAATAGGGACTTTCCATTGACGTCAATGGGTGGAGTATTTACGGTAAACTGCCCACTTGGCAGTACATCAAGTGTATCATATGCCAAGTACGCCCCCTATTGACGTCAATGACGGTAAATGGCCCGCCTGGCATTATGCCCAGTACATGACCTTATGGGACTTTCCTACTTGGCAGTACATCTACGTATTAGTCATCGCTATTACCATGGTGATGCGGTTTTGGCAGTACATCAATGGGCGTGGATAGCGGTTTGACTCACGGGGATTTCCAAGTCTCCACCCCATTGACGTCAATGGGAGTTTGTTTTGGCACCAAAATCAACGGGACTTTCCAAAATGTCGTAACAACTCCGCCCCATTGACGCAAATGGGCGGTAGGCGTGTACGGTGGGAGGTCTATATAAGCAGAGCTACTTAAGATAGATATTAATATATATCTATTGCACTAGCCTTGCG

**Supplementary: sequence validation of the TRS-mutants**

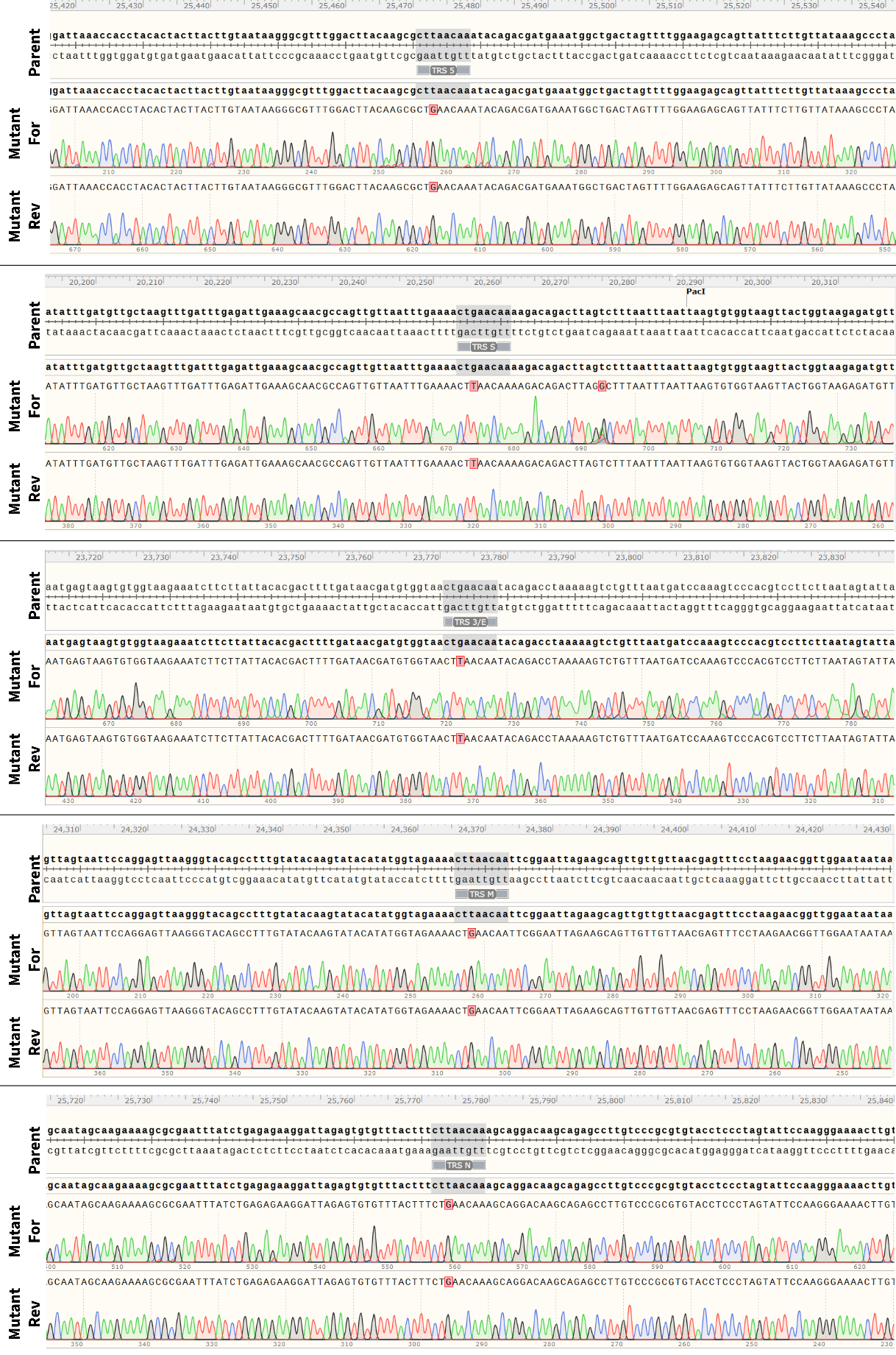

**Supplementary: Replication kinetics of TRS mutant and Chimeras**

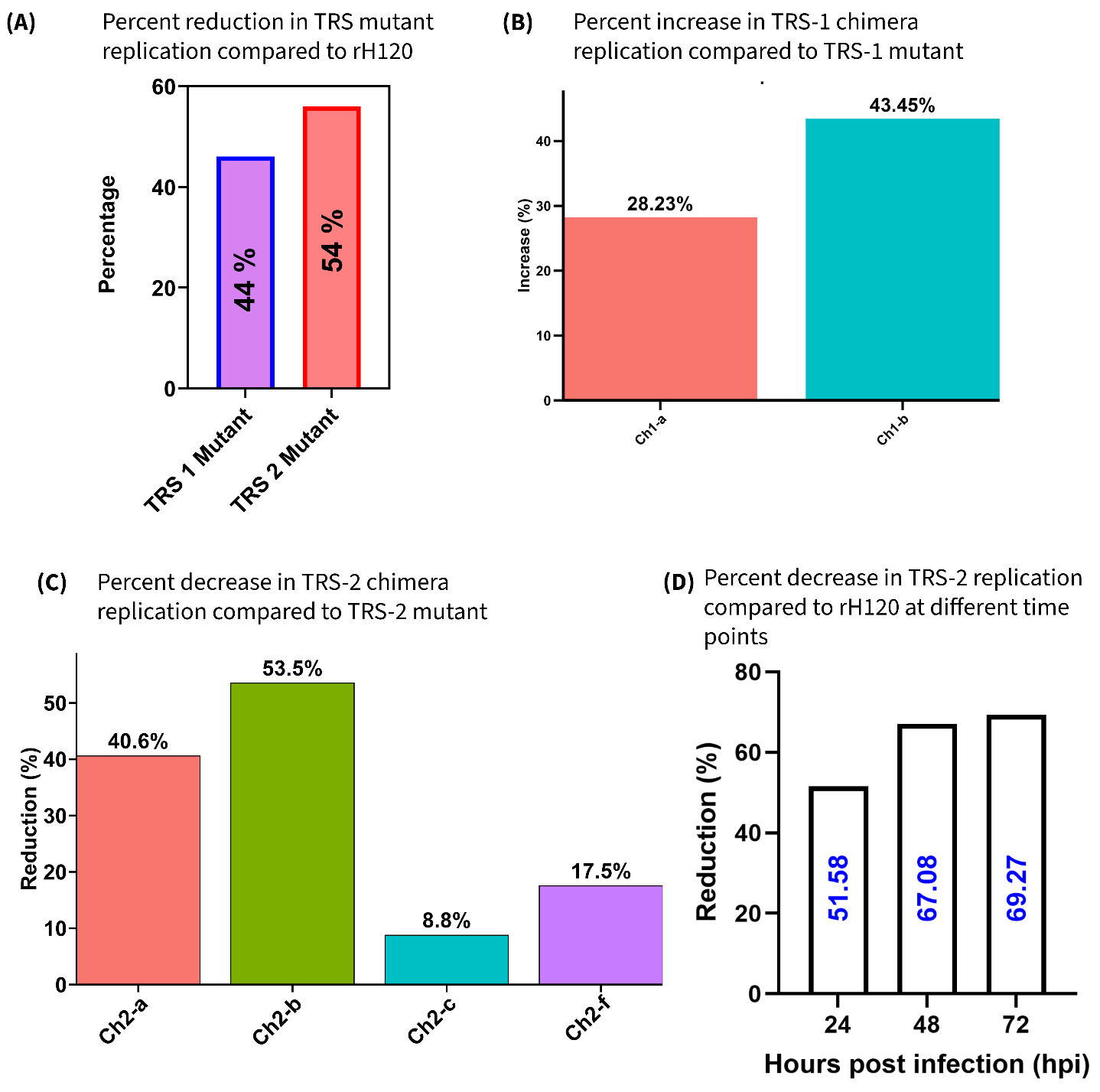
